# Accessible deep learning models for cellular image analysis

**DOI:** 10.64898/2026.12.03.771102

**Authors:** Sam Holtzen, Ahamed Raffey Iqbal, Ross Barnowski, David Van Valen

**Affiliations:** Division of Biology and Bioengineering, California Institute of Technology, Pasadena, CA; Howard Hughes Medical Institute, Chevy Chase, MD, USA

**Keywords:** image analysis, deep learning, spatial transcriptomics, spatial proteomics, cell tracking, PyTorch, TensorFlow

## Abstract

Deep learning models are now standard tools for cellular image analysis, but their utility depends on the software frameworks used to build and deploy them. We have developed a series of models - collectively called DeepCell - for key tasks in cellular image analysis, including cell segmentation (Mesmer), nuclear tracking and segmentation (Caliban), and spot detection (Polaris). These models were originally implemented in TensorFlow, which has since been supplanted by PyTorch as the dominant framework for deep learning research and deployment. Here, we present PyTorch implementations of these four models, each matching or exceeding the accuracy of its TensorFlow predecessor on the original test sets. All four models run without modification on CPUs, NVIDIA GPUs, and Apple Silicon. On Apple laptops, hardware acceleration with Metal Performance Shaders speeds up inference up to 11-fold over the laptop’s CPU, removing the need for dedicated GPUs to run these models locally. Inference code and model weights are publicly available at https://github.com/vanvalenlab and https://huggingface.co/vanvalenlab.

## INTRODUCTION

Modern imaging experiments now routinely generate datasets whose scale and complexity require computational analysis to render them interpretable and draw insightful conclusions about the underlying biology. These methods include spatial proteomics and transcriptomics, which can capture information about the location and abundances of several dozen protein species or several thousand RNA species, respectively, in fixed samples, and live-cell imaging, which can open a window into the dynamic behavior within and between cells. To overcome the performance limitations of classical image processing tools, researchers have turned to deep learning methods^1,2^. These methods can now routinely perform tasks including cell segmentation, cell tracking, and spot detection.

Our lab has contributed to these community efforts through DeepCell, a collection of deep learning models and software for image analysis. DeepCell’s models span cell segmentation^3,4^, cell tracking^5^, spot detection^6^, and cell phenotyping^7^. On the software side, we have developed tools for scalable data labeling with DeepCell Label and model deployment with DeepCell Kiosk^8^. All of these models were originally developed in TensorFlow^9^, which was the leading deep learning framework at the time. Since then, PyTorch^10^ has become the most widely used framework for deep learning research^11^. This shift presents a need for modernization, as PyTorch-based models would enable better integration with modern workflows and leverage a modern ecosystem for local model deployment. PyTorch models can now be deployed on NVIDIA GPUs through the CUDA library and on Apple Silicon through Metal Performance Shaders (MPS) without changing model code.

Here, we present a modernized DeepCell implementation in PyTorch. We re-implemented the cell segmentation model Mesmer^3^, the cell segmentation and tracking model Caliban^5^, and spot detection model Polaris in PyTorch^6^. We show that each re-implemented model matches or exceeds the accuracy of its TensorFlow predecessor on the original test sets. To assess deployment performance, we benchmarked each model on six hardware configurations spanning three CPUs, two NVIDIA GPUs, and the integrated GPU of an Apple M3 laptop; we found that all four models run without modification on each. NVIDIA GPUs accelerated inference up to 51-fold relative to the host CPUs, and MPS acceleration on a laptop up to 11-fold, demonstrating that a modern laptop is sufficient to run these models at practical speeds.

## RESULTS

### PyTorch implementation of Mesmer for whole-cell and nuclear segmentation

Mesmer^3^ is a deep learning model for nuclear and whole-cell segmentation of tissue images, trained on TissueNet, a dataset of more than one million paired whole-cell and nuclear annotations^3^. Its model consists of a ResNet50 backbone^12^ coupled to a feature pyramid network (FPN)^13^ with four semantic heads^14^ (Figure 1A). These heads act in pairs: for both nuclei and whole cells, one head predicts the inner distance transform while the other classifies each pixel as foreground, background, or boundary. Because PyTorch provides implementations and pre-trained weights for most established architectures, we built the PyTorch version of Mesmer from these components, initializing the ResNet50 backbone with weights pretrained on ImageNet^15^ and implementing the FPN and semantic heads to match the original TensorFlow implementation. Training followed the original protocol^3^ (STAR Methods), and the resulting model has *∼*26M trainable parameters, which fits on most GPUs and in memory for CPU inference. As before, Mesmer takes as input a nuclear image (e.g., DAPI or Hoechst) and a membrane or cytoplasm image (e.g., E-cadherin or CD45); images of arbitrary size are contrast-equalized, tiled to the model’s input shape, processed in batches, and reassembled, after which peaks in the predicted inner distance transform seed a watershed algorithm that produces the final nuclear and whole-cell masks.

**Figure 1:**
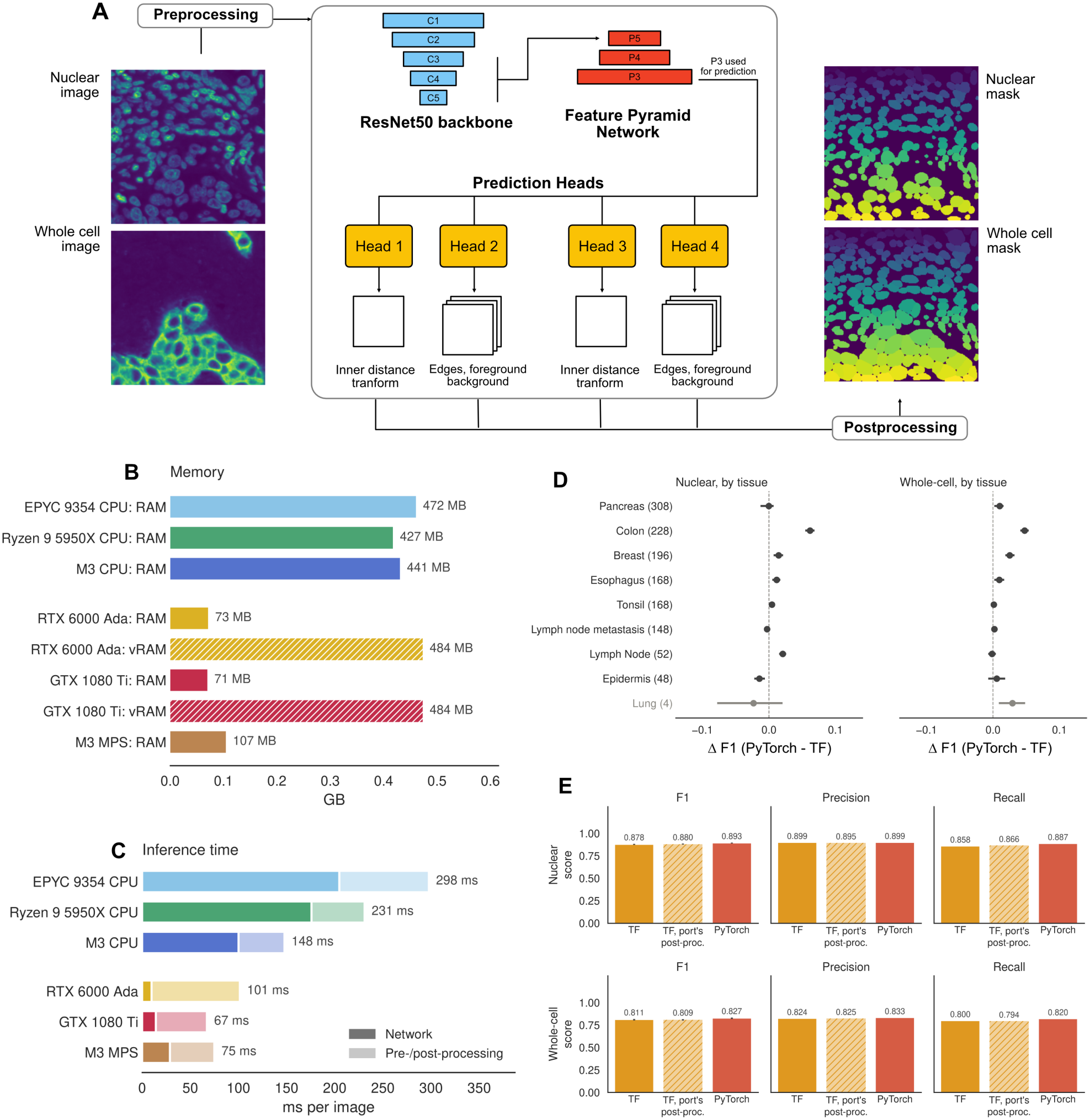
Implementation of DeepCell’s Mesmer application in PyTorch. A) The architecture of Mesmer and its PanopticNet model. B) Memory requirements per image inference. C) Inference time required per image split into time spent evaluating the network and pre/post-processing. D) Change in accuracy between the PyTorch and TensorFlow models by tissue type and cellular compartment. E) The pooled F1/precision/recall for the PyTorch and TensorFlow models, and for the TensorFlow model with the PyTorch post-processing. Error bars represent 95% confidence intervals based on 1,000 bootstrapped resamples.

We then compared the TensorFlow model to the PyTorch implementation. We evaluated both models on 1,320 test set images and found that PyTorch Mesmer scored higher than the released TensorFlow model on both compartments: the nuclear F1 score increased from 0.878 to 0.893, and the whole-cell F1 increased from 0.811 to 0.827 (Figure 1E). In addition, the PyTorch model showed comparable or higher accuracy on most tissue types, specifically colon and breast, and slightly lower accuracy only for epidermal nuclei (Figure 1D). At first, we thought this could be due to differences in post-processing parameters; however, when we applied PyTorch’s optimized post-processing to the TF model, PyTorch still showed a higher F1 than the original model by 0.013 for nuclei and 0.018 for whole cells (Figure 1E). The gain therefore comes from the retrained network, and not the exact post-processing parameters.

To benchmark Mesmer’s performance across a variety of computing platforms, we evaluated the models end-to-end on several platforms: three CPUs (M3 SoC CPU, EPYC 9354 CPU, and Ryzen 9 CPU) and three GPUs (RTX 6000 Ada, GTX 1080 Ti, and M3 SoC GPU). PyTorch Mesmer segmented a test image end-to-end in 148-298 ms on CPUs and in 67-101 ms with hardware acceleration. The network alone ran 12-21-fold faster on NVIDIA GPUs than on the same machine’s CPU and 3.5-fold faster on MPS than on the M3 CPU; however, the total speedup was only 2-3.4-fold, since pre- and post-processing run on the CPU and dominate end-to-end inference time on accelerators (Figure 1C). We also tracked the model’s memory footprint on each platform. CPU inference required 0.5 GB of extra RAM, and GPU inference required 0.5 GB of tensor memory in addition to approximately 100 MB of host RAM (Figure 1B).

### PyTorch implementation of Caliban’s nuclear segmentation model

Caliban included a nuclear segmentation model alongside its tracking model^5^. It segments nuclei in fluorescence time-lapse images so that they can be passed to the tracking model, and was trained on the DynamicNuclearNet segmentation dataset, which contains 600,000 temporally consistent nuclear segmentations. Like Mesmer, the segmentation model is a Panoptic-Net^14^ (Figure 2A) and uses an EfficientNetV2-L backbone^16^ linked to a Feature Pyramid Network (FPN)^13^. Three semantic heads read the finest level of the FPN and predict, at the input resolution, the inner distance transform, the outer distance transform, and a foreground/background map of nuclei. We implemented this network in PyTorch, following the layer wiring, batch-normalization settings, and weight initialization of the original TensorFlow model, and trained it on the same data split starting from ImageNet-pretrained backbone weights^15^. The model has *∼*119M trainable parameters. Like Mesmer, the model takes as input a nuclear image (e.g., DAPI, Hoechst, or a genetically encoded H2B fusion protein) of arbitrary size, which is contrast-equalized, tiled to the model’s input shape, processed in batches, and reassembled, after which peaks in the predicted inner distance transform seed a watershed algorithm that produces the final nuclear masks.

**Figure 2:**
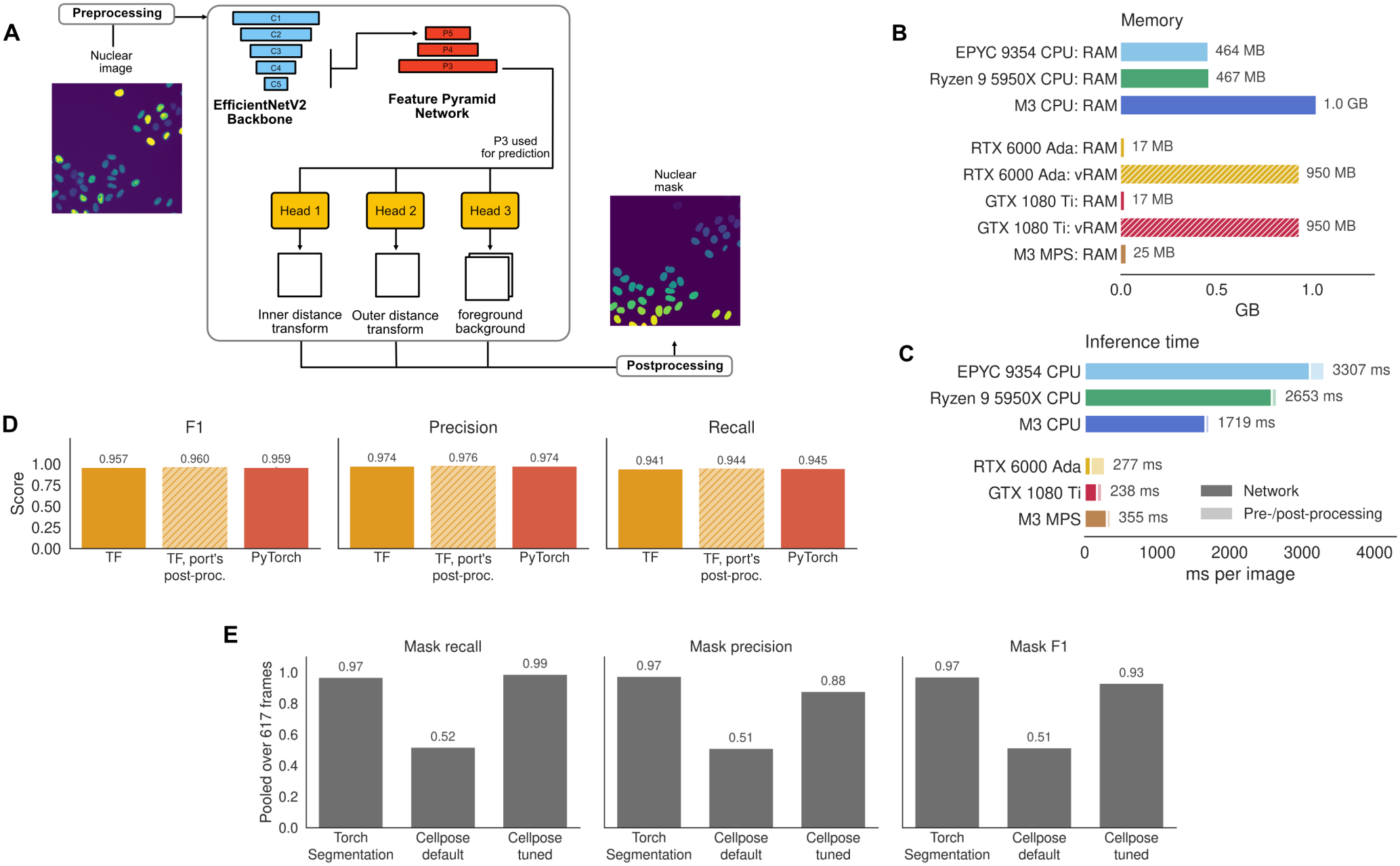
Implementation of Caliban’s nuclear segmentation module in PyTorch. A) The architecture of Caliban’s nuclear segmentation module and its PanopticNet model. B) Memory requirements per image inference. C) Inference time required per image split into time spent evaluating the network and pre/post-processing. D) Accuracy metrics for the PyTorch and TensorFlow model using their respective post-processing parameters, and the TensorFlow model using the validation-tuned parameters from the PyTorch model. E) A comparison of Caliban’s segmentation module against Cellpose-SAM with both default settings and settings tuned on the validation set. Error bars represent 95% confidence intervals based on 1,000 bootstrapped resamples.

We then benchmarked our implementation of Caliban’s segmentation model on the same six computational platforms (Figure 2B-C). Segmenting a 512*×*512 image took 1.7 to 3.3 seconds on the CPUs, and hardware acceleration showed a 4.8- to 12-fold speed-up in paired host CPU/GPU comparisons. On the RTX 6000 Ada GPU, the network itself took only 81 ms per image, 38-fold faster than on the EPYC CPU, so CPU-bound pre- and post-processing accounted for most of the end-to-end time; as a result, the older GTX 1080 Ti in a host with a faster CPU segmented images slightly faster end-to-end. Inference required less than 1 GB of GPU memory and under 0.5 GB of additional RAM on the x86 CPUs (1.0 GB on the M3 CPU), and the predicted masks were identical across all six platforms. To compare our implementation with the original model, we segmented all 717 images of the test split with both implementations and scored them with the same object-level metrics (Figure 2D). Overall, these results indicate that the PyTorch and TensorFlow implementation showed equivalent performance on the same tasks. We also compared compareddel to a state-of-the-art generalist model, Cellpose-SAM^17^. With the defaults, Cellpose-SAM showed lower F1, precision, and recall scores than our model (Figure 2E). With tuning of the model’s postprocessing parameters, it improved, but did not reach our model’s accuracy metrics (Figure 2E).

### PyTorch implementation of Caliban’s cell tracking model

Caliban^5^ also included a cell tracking model to track cells across frames and identify cell divisions to construct cell lineages. It was also trained on DynamicNuclearNet, a dataset of approximately 15,000 trajectories with more than 2,200 division events^5^. The tracking model takes as input a movie of fluorescently labeled nuclei together with the corresponding nuclear masks (Figure 3A). A pre-processing step extracts three sets of features for each cell (its appearance, a 32*×*32-pixel crop of the nucleus; its centroid; and its morphology, defined by area, perimeter, and eccentricity) and uses the centroids to build an adjacency matrix linking cells within 89 pixels of each other. These features are then passed to a neighborhood encoder (Figure 3B), in which separate encoders embed each cell’s appearance, centroid, and morphology before a graph attention network^18^, implemented with PyTorch Geometric^19^, updates these embeddings over two graph layers so that each cell’s representation reflects its neighbors. A delta encoder (Figure 3C) then integrates tracking history by passing the centroid and neighborhood embeddings from the previous seven frames through long short-term memory (LSTM) layers^20^, while embedding the displacement from each track’s last position to each candidate cell. Finally, a tracking decoder (Figure 3D) compares each existing track with each candidate cell and outputs the probabilities that the two are the same cell, different cells, or related by division; these probabilities define the costs of a linear assignment problem, which we solve with the Hungarian algorithm^21^. With only *∼*270K trainable parameters, the model can run on any of the platforms we tested.

**Figure 3:**
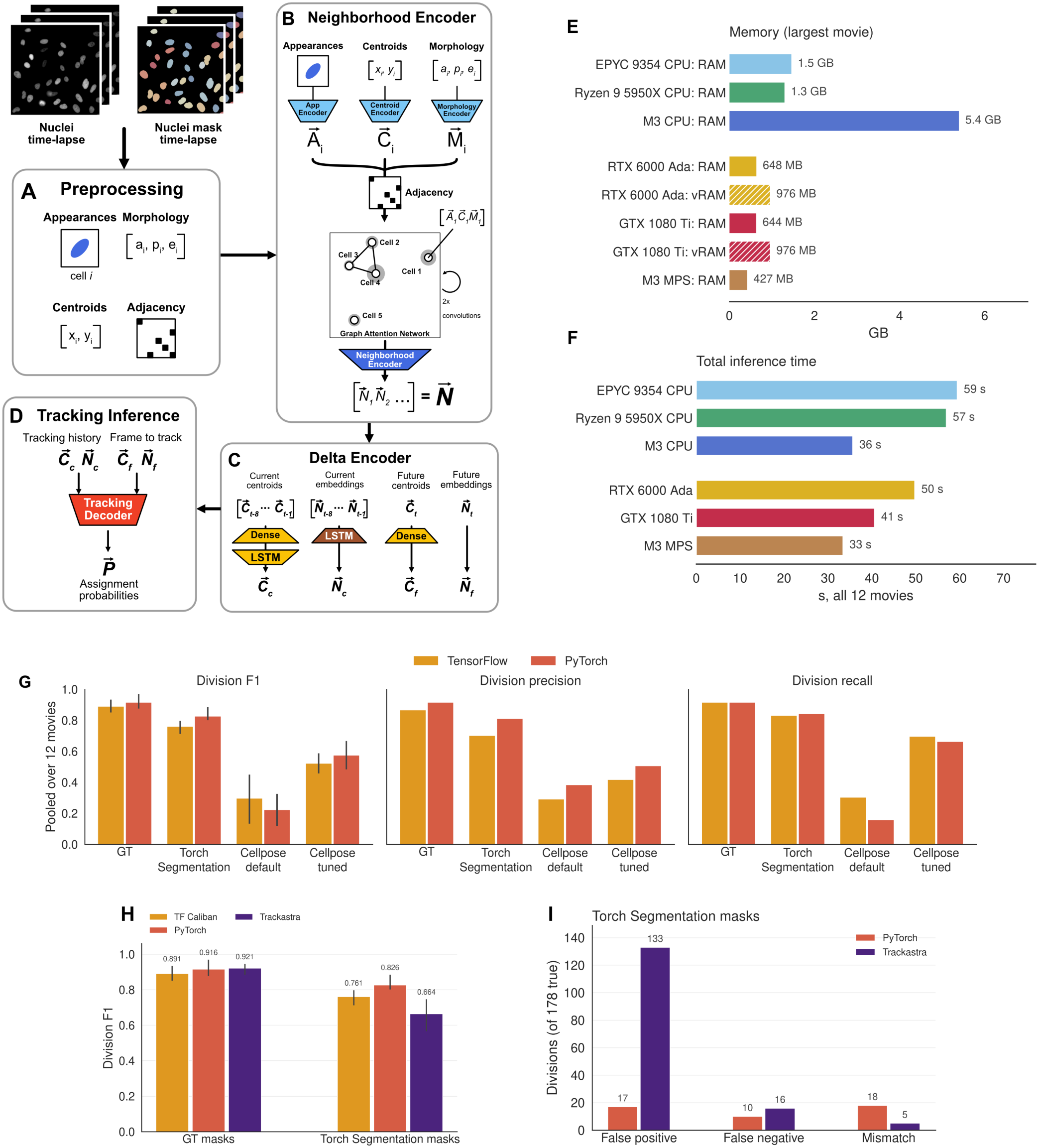
An implementation of Caliban’s tracking model in PyTorch and PyTorch Geometric. A-D) The pre-processing pipeline, neighborhood encoder, delta encoder, and inference decoder of the cell tracking model. E) The largest memory change from baseline recorded during inference of all 12 time-lapse images. F) The total inference time required to run inference for all 12 time-lapse images. G) Total metrics for division F1, precision, and recall for the PyTorch and TensorFlow models on a variety of nuclear masks: the ground truth (GT), Caliban’s segmentation module (Torch Segmentation), Cellpose-SAM with default settings (Cellpose default), and Cellpose-SAM tuned on the validation set (Cellpose tuned). H) A comparison of division F1 scores between the TensorFlow Caliban, PyTorch Caliban, Trackastra with default parameters. Division F1 is plotted for both the ground truth masks and those generated by Caliban’s segmentation module. I) The distribution of failure modes between the PyTorch tracking module and Trackastra. Error bars represent 95% confidence intervals based on 1,000 bootstrapped resamples.

We reimplemented Caliban’s tracking model in PyTorch and benchmarked its performance on a variety of platforms available to most scientists. We ran all 12 test movies on the six platforms described for the previous models. CPU evaluation required 1.3-1.5 GB of memory, except for the M3 CPU run (Figure 3E). This is most likely due to Apple Silicon’s unified memory. On NVIDIA GPUs, peak allocated VRAM was about 1 GB, and scaled with the number of cell instances (Figure 3H). Total time ranged from 33 s on the M3 MPS platform to 59 s on the EPYC 9354 CPU (Figure 3F). Most of this time was spent in pre-processing. GPUs cut the per-instance tracking cost about three-fold (0.23 ms on the EPYC CPU vs 0.07-0.08 ms on NVIDIA GPUs), but a fixed overhead of about 0.8 s per movie per stage made the RTX 6000 Ada slower overall than the GTX 1080 Ti and the M3 CPU. The models also showed similar error rates on paired time-lapse images, with comparable performance between the PyTorch and TensorFlow model on bulk metrics (Figure 3G).

Because segmentation and tracking models are often used in tandem, we assessed the effect of using predicted nuclear masks rather than ground truth masks for tracking. To do this, we segmented the test set masks using two models: Caliban’s segmentation model (referred to here as Torch Segmentation), and Cellpose-SAM^17^ with default postprocessing parameters and those tuned on the validation set for optimal division F1. We found that using Caliban’s segmentation model led to a modest decrease in division F1, precision, and recall for both the TensorFlow and PyTorch models (Figure 3G). When we segmented nuclei with Cellpose-SAM using its defaults, division metrics decreased dramatically. Tuning Cellpose-SAM on the validation set improved the accuracy metrics but did not match Caliban’s accuracy on either ground-truth masks or those predicted by Caliban’s segmentation model. In addition, we compared our model to the generalist tracking model Trackastra^22^, another model that uses a similar encoder-decoder architecture. We found that Trackastra showed slightly higher division F1 metrics than Caliban’s tracking module (Figure 3H). When run on nuclear masks predicted by Caliban’s segmentation model, however, Trackastra showed a decrease in F1 (Figure 3H). This was because Trackastra tended to mistake split nuclear masks for division events (Figure 3I). Overall, implementation of Caliban’s tracking model in PyTorch uses the platform’s flexibility to make analysis of live-cell imaging datasets accessible to researchers with diverse computing resources.

### PyTorch implementation of DeepCell’s spot detection for analyzing spatial transcriptomic datasets

Polaris^6^ is a pipeline for detecting and decoding spots in image-based spatial transcriptomics data, including data from *in situ* sequencing^23^, MERFISH^24^, and seqFISH^25^. Because these methods read out RNA identity over sequential rounds of fluorescence imaging, accurate spot detection is essential for accurate decoding. Polaris consists of two models: a deep learning model for spot detection, which was trained on consensus labels derived from a panel of classical spot detection algorithms, and a probabilistic model for gene decoding^6^. As the decoding model was implemented in Pyro^26^, which is itself built on PyTorch, we re-implemented only the spot detection model. This model uses a batch-normalized FeatureNet - a convolutional neural network with the receptive field as the key architectural parameter - with skip connections^27^ as its backbone. This backbone is connected to two prediction heads (Figure 4A): a classification head, which predicts the probability that each pixel contains a spot, and a regression head, which predicts the *x* and *y* offsets from each pixel to the nearest spot. During training, the classification head loss is calculated using cross-entropy, but the regression loss is limited to a basin surrounding the spots. After tiling and processing images of arbitrary size, local maxima in the spot probability map define each spot’s pixel location, and adding the predicted offsets to that pixel yields its sub-pixel location. The model was trained as previously described^6^ and has *∼*2.5M trainable parameters.

**Figure 4:**
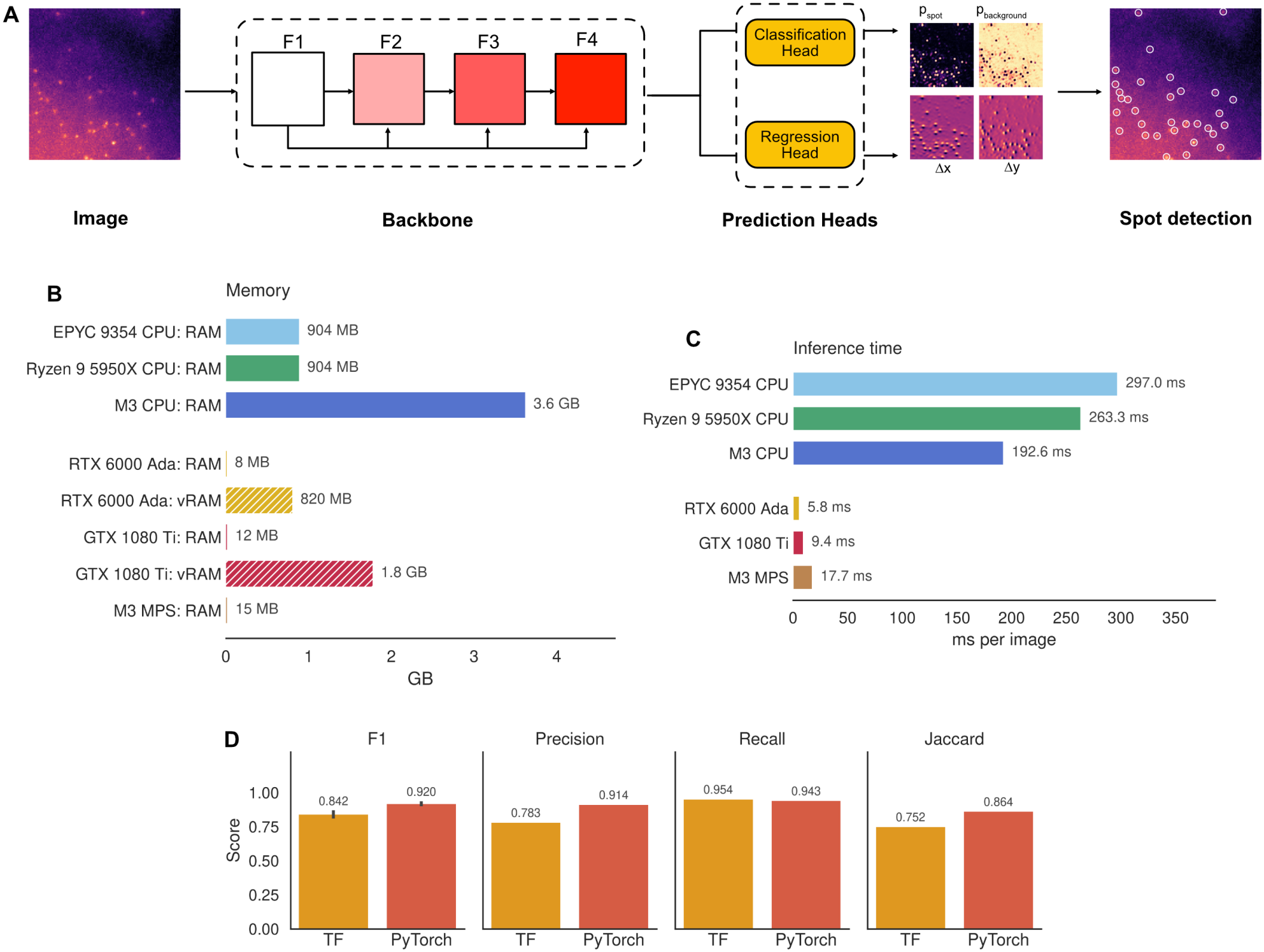
Implementation of Polaris’s spot detection model in PyTorch. A) The architecture of the spot detection model. B) Peak memory footprint of the spot detection model on each evaluation platform. C) Average per 128 *×* 128 px image evaluation time on each evaluation platform (batch size 16). D) Accuracy metrics for the PyTorch and TensorFlow models at the TensorFlow model’s default threshold (0.995, *τ ≤* 1, 94 images). Error bars represent 95% confidence intervals based on 1,000 bootstrapped resamples.

We evaluated the spot detection model on the platforms described previously. In parallel, we ran the original TensorFlow SpotDetection model on the same test data. To tune the models’ post-processing parameters, we captured both models’ performance with the TensorFlow default threshold of 0.995 for detecting spots (Figure 4D). We did not tune the threshold because, during paired detection/decoding, the detection step should report every candidate spot, and the decoding model assigns spurious spots to a background class. That said, users may tune the detection threshold if necessary to fit their inference task. When run on hardware accelerators, the model showed an 11- to 51-fold speedup per image (Figure 4C). Memory usage on the GPU and CPU is similar, except for the M3 CPU, which increased to 3.7 GB. This is most likely due to an accounting effect of macOS unified memory (Figure 4B). Overall, we show that the PyTorch implementation of Polaris’s spot detection model achieves equivalent spot-detection performance and a large speed increase compared with the TensorFlow model.

## DISCUSSION

As biological imaging datasets grow, so must the speed, accuracy, and availability of models to analyze them quantitatively. With the advent of open-source, community-maintained deep learning models, the scientific community has unprecedented access to resources that make analysis of these datasets easier and more accessible. In recent years, PyTorch has become the dominant framework for research computing^10,11^. Therefore, when possible, it is important to adapt models to new frameworks and take advantage of benefits such as hardware flexibility and longevity. To that end, we modernized three of DeepCell’s models in PyTorch: the whole-cell and nuclear segmentation model Mesmer^3^, the spot detection model from Polaris^6^, and the segmentation and tracking models from Caliban^5^. All three ran without modification on hardware ranging from data center GPUs to a laptop.

These implementations also lower the barrier to future work. Researchers with their own training data can fine-tune these models within the PyTorch ecosystem, and maintaining Mesmer in PyTorch keeps it compatible with downstream models that build on its segmentation, such as DeepCell Types^7^. Looking forward, we plan to expose these models through standards for agentic workflows to further reduce the barrier to entry for performing cellular image analysis. This work also helps ensure that models in this domain are open and deployable on a variety of silicon, enabling broad accessibility throughout the life sciences.

### Limitations of the study

This study has several limitations. We tested six common platforms rather than a systematic hardware sweep, and did not test inference on a Windows system. The TensorFlow models ran on CPU only, so we did not compare the two frameworks’ speed. We tuned post-processing for the PyTorch models on validation data but used the TensorFlow models’ shipped settings. For spot detection, both models used the TensorFlow default threshold. For Mesmer and the nuclear segmentation model we additionally ran the TensorFlow networks with the PyTorch settings, but did not tune them separately. Each PyTorch model was trained with a single seed, except spot detection. For this model, we chose the best seed based on the test-split F1. We did not measure GPU memory on Apple Silicon, and we took timings on a shared server.

## RESOURCE AVAILABILITY

### Lead contact

Requests for further information and resources should be directed to, and will be fulfilled by, the lead contact, David Van Valen.

### Materials availability

This study did not generate new materials.

### Data and code availability

- The source code for all models is available on GitHub, and is publicly available as of the date of this publication.
- The model weights are available on Hugging Face.
- The training data and additional information required to reanalyze the data reported in this paper are available from the lead contact upon request.

## ACKNOWLEDGMENTS

We are grateful to Henrietta Lacks, now deceased, and the Lacks family for their contributions to biomedical research. This work was supported by awards from the Shurl and Kay Curci Foundation (to D.V.V.), the Rita Allen Foundation (to D.V.V.), the Susan E. Riley Foundation (to D.V.V.), the Pew-Stewart Cancer Scholars program (to D.V.V.), the Gordon and Betty Moore Foundation (to D.V.V.), the Michael J. Fox Foundation through the Aligning Science Across Parkinson’s consortium (to D.V.V.), the Heritage Medical Research Institute (to D.V.V.), the National Institutes of Health (NIH) New Innovator program (DP2-GM149556) (to D.V.V.), the NIH HuBMAP consortium (OT2-OD033756) (to D.V.V.), the Howard Hughes Medical Institute Freeman Hrabowski Scholars program (to D.V.V.), and the Caltech BBE Divisional Postdoctoral Fellowship (to S.H.).

## AUTHOR CONTRIBUTIONS

Conceptualization, S.H. and D.V.V.; methodology, S.H., R.B., and D.V.V.; investigation, S.H., A.I., and D.V.V.; original draft, S.H., D.V.V.; review & editing, S.H., D.V.V., and R.B.; funding acquisition, D.V.V.; supervision, D.V.V.

## DECLARATION OF INTERESTS

D.V.V. is the scientific founder of Aizen Therapeutics and holds equity in the company. The other authors declare no competing interests.

## DECLARATION OF GENERATIVE AI AND AI-ASSISTED TECHNOLOGIES

During the preparation of this work, the author(s) used Claude to debug the code for the new models, write the benchmark and analysis code, and proofread the manuscript. After using this tool, the author(s) reviewed and edited the content as needed and take(s) full responsibility for the content of the publication.

## STAR METHODS

**Key resources table**

### Method details

#### Mesmer

##### Image pre-processing

We implemented Mesmer in PyTorch following the architecture described previously^3^, and used the TissueNet v1.1 dataset for training. To normalize input images, Mesmer conducts several pre-processing steps. The input image is first passed through a percentile thresholding step, in which image pixels exceeding a specific percentile (default is 99.9^th^ percentile) are capped at the 99.9^th^ percentile pixel value. The image intensity is scaled to the range [0, 1], and contrast is equalized using Contrast Limited Adaptive Histogram Equalization (CLAHE). These pre-processing steps are implemented using Scikit-Image^28^. Since PanopticNet accepts 256 *×* 256 images, we tile the images to this size with a 25% overlap for reconstruction after inference.

##### Model architecture

Mesmer’s deep learning module is a PanopticNet^14^. Two channels encoding each pixel’s x and y coordinates are concatenated to the cytoplasmic and nuclear channels, and a 1*×*1 convolution maps the four channels to the three input channels of a ResNet50^12^. Backbone levels C3-C5 feed a Feature Pyramid Network^13^ through 1*×*1 lateral convolutions and a top-down pathway with bilinear 2*×* upsampling. Four semantic heads read the finest pyramid level, P3. Each head upsamples P3 to the input resolution, then applies a 1*×*1 convolution (128 filters) with batch normalization and ReLU, and a final 1*×*1 convolution. The first two heads predict the inner distance transform and the foreground, background, and nuclear perimeter, respectively. The final two heads predict the inner distance transform and the foreground, background, and perimeter of the whole cell, respectively.

##### Image post-processing

After inference, the output images are stitched together using the tiling scheme returned in the pre-processing step. To convert these stitched transforms into masks, we use a marker-based watershed algorithm^29^. First, we use the H-maxima algorithm^28^ on the predicted inner distance transform (*h* = 0.05 nuclear, *h* = 0.1 whole-cell, disk radius 1, interior threshold 0.2 after Gaussian blur *σ* = 1) to identify object centroids, which we use as seeds for the watershed algorithm. We then find foreground pixels by thresholding the foreground predictions returned by the second semantic head. We use these masks and markers as inputs to the marker-based watershed algorithm to produce the rough labeled image. Finally, we removed objects smaller than 25 square pixels and filled holes smaller than 15 square pixels before returning the final labeled image. These parameters were selected by a grid search on the validation split for the trained PyTorch weights.

##### Model training

The input dataset was split into training, validation, and test sets. We used 80% of the original 512*×*512 crops as training data, with cropping, rotation, and flipping. The remaining data was split evenly between the validation and test sets and randomly cropped to 256 *×* 256. The model was trained using the Adam optimizer with *ɛ* = 10*^−^*^7^ and a learning rate of 10*^−^*^4^ ^30^. We scheduled the learning rate to decrease exponentially 0.99*^epoch^*. We used a gradient clipping value of 10*^−^*^3^ per tensor and a batch size of 8 images. We included augmentations that flipped, cropped to 256 *×* 256 px, rotated *±*180*^◦^*, and zoomed to 0.7-1.43 to increase the training diversity. Training images with fewer than 20 cells were excluded. We evaluated model loss for each head separately using either mean-squared error loss for continuous predictions (weighted by 0.01 before summing) or weighted categorical cross-entropy loss for categorical predictions. Losses from each head were averaged and summed together to yield the scalar loss used in backpropagation. The model trained for 100 epochs in approximately 2 hours on one RTX 6000 Ada GPU. The model with the lowest validation loss (epoch 94) was saved and evaluated using the test set.

### Caliban’s segmentation module

#### Image pre-processing

We implemented Caliban’s segmentation module in PyTorch following the NuclearSegmentation application and training notebook of deepcell-tf^5^. Input images have a single nuclear channel. If a pixel size is supplied, images are first rescaled to the model resolution of 0.65 µm per pixel; images without a recorded pixel size are not rescaled. Each image is min-max normalized and contrast-equalized with CLAHE (scikit-image equalize_adapthist, kernel size one-eighth of the image dimensions)^28^; unlike Mesmer, no percentile clipping is applied. The image is tiled into 256*×*256 tiles with 25% overlap, and tiles are passed through the network in batches of four.

#### Model architecture

Like Mesmer, the segmentation module uses a PanopticNet^14^ as its deep learning module. Two channels encoding each pixel’s x and y coordinates are concatenated to the image, and a 1*×*1 convolution maps the three channels to the three input channels of an EfficientNetV2-L backbone^16^. Backbone levels C1-C5 feed a Feature Pyramid Network^13^ through 1*×*1 lateral convolutions and a top-down pathway with bilinear 2*×* upsampling. Three semantic heads read the finest pyramid level, P1; coarser pyramid outputs do not contribute to the output and are not instantiated. Each head upsamples P1 to the input resolution, then applies a 1*×*1 convolution with batch normalization and ReLU, and a final 1*×*1 convolution. The first two heads predict the inner and outer distance transforms (ReLU output); the third predicts background and foreground probabilities.

#### Image post-processing

After inference, the output images are stitched together using the tiling scheme returned in the pre-processing step. To convert these stitched transforms into masks, we use a marker-based watershed algorithm^29^. First, we use the H-maxima algorithm^28^ on the predicted inner distance transform (*h* = 0.2, disk radius 3 px) to identify object centroids, which we use as seeds for the watershed algorithm. We then find foreground pixels by thresholding the outer distance predictions greater than 0.03. These masks and markers are used as inputs to the marker-based watershed algorithm to produce a rough labeled image. These parameters were selected by a grid search on the validation split for the trained PyTorch weights. The TensorFlow model was evaluated with its original parameters.

#### Model training

The model was trained on the DynamicNuclearNet segmentation dataset (4,950 training, 1,417 validation, and 717 test images of 512*×*512 pixels from six cell lines). Training images without labeled nuclei were excluded. After CLAHE normalization, training images were augmented by random cropping, zooming by a random factor between 0.75 and 1.33 per axis, rotation *±*180*^◦^* and flipping, and resized to 256*×*256. Validation images were center-cropped to 256*×*256 but not augmented. The loss was the sum of the mean-squared error of each distance head and 0.01 times a class-weighted categorical cross-entropy for the foreground/background head, with class weights computed per batch. We used the Adam optimizer^30^ with a learning rate of 10*^−^*^4^ (Adam epsilon *ɛ* = 10*^−^*^7^) decayed by 0.99 per epoch, gradient clipping at a norm of 10*^−^*^3^ per weight tensor, a batch size of 32, and 16 epochs, starting from ImageNet-pretrained backbone weights. If the validation loss did not improve for five epochs, the learning rate was reduced to one-tenth. The weights with the lowest validation loss were kept. Training took *∼*20 minutes on a single RTX 6000 Ada GPU.

### Tracking

#### Linear assignment problem

Our implementation is outlined in full in the original Caliban paper^5^. We framed cell tracking as a linear assignment problem (LAP). In brief, we aim to match each track in previous frames *t*_0:_*_n−_*_1_ with each cell in frame *t_n_* such that the cost of this match is minimized. We therefore frame these assignment costs as classification probabilities: *p_same_* is the probability that cell 1 in frame *t_n_* and a track in frames *t*_0:_*_n−_*_1_ are the same entity; *p_different_* is the probability that these entities are different; and *p_div_* is the probability that there is a parent/child relationship between these cells. We then convert these probabilities to costs *c* = 1 *− p_same_* and use the Hungarian algorithm^21^ to solve the linear assignment problem. In the simplest scenario, the established track *k*_1_ in frame *t_n−_*_1_ has no neighbors and has a centroid and appearance that are identical to those of cell 1 in frame *t_n_*. In this situation, the probability that the cell in frame *t_n−_*_1_ and the cell in frame *t_n_* (*p_same_*) would be very close to 1, and therefore *c_same_* is very close to 0. This cell would be assigned to track *k*_1_. If cell 2 in this frame has a low *p_same_* for *k*_1_, but high *p_same_* for a different track *k*_2_, cell 2 would instead be assigned to *k*_2_. Birth and death costs for solving the LAP *c_birth_* and *c_death_* are fixed at 0.999.

As a confounding factor, cells may enter or leave the field of view, leading to an unbalanced assignment problem. To handle this, every object in previous frames may be assigned to a “shadow object,” corresponding to a birth (creation of a new track) or a death (termination of an old track). If a cell disappears, a track is left without a new cell. If *c_same_* of assigning this track a cell is too high, or if there are no cells left to assign, the track is terminated (a death). If the cost of assigning a cell to any established track is too high, or there are no remaining tracks to assign cells to, we assume this cell is a newcomer, and a track is created (a birth).

Since object divisions are not natively handled by LAP solvers, mitosis events constitute a special case. Each time a new track is created, we search for tracks that have a high probability of mitosis (*p_div_*). A division event is assigned such that it satisfies three criteria: 1) the potential parent cell is found to have a *p_div_* that exceeds a set mitosis threshold probability, 2) the potential parent cell has not divided before, and 3) the potential parent cell has not just been born. If these criteria are met, then the algorithm overrides the parent’s “self-assignment” after the LAP is solved. After a parent is assigned, the parent track is “capped” so that assigning any new cells to this track is prohibitively expensive, and a child cell track is created.

#### Image pre-processing

Time-lapse images and masks are pre-processed by resizing to an image size of 0.55 µm/px and extracting several parameters about each object in the image: 1) appearances, which are bounding-box-masked crops of the nucleus, z-normalized to the cell’s pixels, padded to a square, then resized to 32 *×* 32 px, 2) centroids, which indicate the cell’s location in the image, and 3) the cell’s morphology, composed of area, perimeter and eccentricity. In addition, we use the centroids to generate a binary adjacency matrix with self-loops for each frame, where each cell is linked to neighboring cells within an 89-pixel distance.

#### Model architecture

The tracking model has three modules: the neighborhood encoder, the delta encoder, and the tracking decoder. Features from the pre-processing step are fed into three input heads. The appearance features are encoded using a convolutional neural network, while the centroid and morphology features are encoded by a dense neural network to convert them into embeddings. The appearance, morphology and centroid embeddings are concatenated and embedded. We then constructed a graph attention network (GAT)^18^ using the adjacency matrix. The concatenated embeddings are updated by two graph attention layers and, combined with the centroids and morphology, yield the final neighborhood embeddings.

The delta encoder module incorporates tracking history to compare past embeddings with the current frame to be tracked. The model does this by passing neighborhood and centroid embeddings from frame [*t_n−_*_7_*, t_n_*] through two long short-term memory (LSTM) modules^20^, which integrate temporal information into each cell’s neighborhood and centroid embeddings, one per feature. This module yields four tensors: the historical neighborhood and centroid embeddings (*N⃗_c_, C⃗_c_*), and the delta embeddings of the objects to be tracked (*N⃗_f_, C⃗_f_*).

The tracking decoder passes the concatenated embeddings through a fully connected layer. Finally, these embeddings are passed through an output layer and softmaxed to return predictions for three classes: 1) the probability that a cell in frame *t_n−_*_1_ is different than a cell in frame *t_n_* (*p_different_*), 2) the probability that these two cells are the same cell (*p_same_*), or 3) the probability that the cell in frame *t_n−_*_1_ undergoes division to generate two or more cells in frame *t_n_* (*p_div_*).

#### Model training

We trained the model on the DynamicNuclearNet-tracking v1.0 dataset, consisting of 91 training, 27 validation, and 12 test time-lapse images^5^. We trained the neighborhood encoder, delta encoder, and tracking decoder end-to-end. The model was trained to compare a set of historical frames [*t_n−_*_7_*, t_n_*] to the current frame *t_n_*_+1_. Each batch of comparisons (i.e., *t_n−_*_5_ to *t_n−_*_4_, *t_n−_*_7_ to *t_n−_*_6_, and so on) contributed to the loss calculation. Since this was a classification problem, we used a weighted categorical cross-entropy loss, with weights fixed at [1, 10, 100] for different, same, and division classes, respectively. We used the rectified Adam optimizer^31^ with a learning rate of 10*^−^*^3^ and a gradient clip of 1. We used a batch size of 8 and trained the model for up to 50 epochs, with early stopping if the validation loss did not drop for 10 epochs. If the validation loss did not improve for five consecutive epochs, the learning rate was multiplied by 0.2. We chose the division threshold of 0.5 via a sweep on the 27 validation movies.

### Spot Detection

#### Image pre-processing

Our implementation is outlined in full in the Polaris publication^6^ in addition to the description of the spot decoding algorithm. We provide a brief overview of the model architecture, pre- and post-processing, training, and evaluation.

Before inference, we pre-processed images by min-max normalizing pixel intensities to the range [0, 1]. The input shape to the model is 128 *×* 128, so images larger than this were tiled with no overlap.

The training data coordinates are stored as a list of tuples. To convert these to a format that can be easily compared to the model output, we generated four target tensors. The first is a tensor of zeros, with ones at elements corresponding to the integer pixel locations, yielding the “spot probability” tensor. The second is the boolean inverse of this first tensor, yielding the “background probability” tensor. The third and fourth are regression matrices, whose elements correspond to the signed offset to the nearest spot in the x- and y-directions, respectively.

#### Model architecture

The deep learning model was based on a FeatureNet backbone with batch normalization and skip connections^27^, which we implemented in PyTorch with custom layers. In brief, the network is generated recursively as defined by the receptive field (default of 13) and the number of skips. The input image undergoes a full convolution to yield feature F1, which is then concatenated with the original image and convolved again to give feature F2. This repeats a total of 4 times to yield feature F4. In this way, the model always sees the original pixel values during training and inference. The final layer F4 is sent to two prediction heads. The first head is a classifier that predicts pixel-wise probabilities that a spot is present in that region. The second head is a regressor, predicting the X and Y offsets at each pixel needed to yield sub-pixel accuracy for spot locations.

#### Image post-processing

The classification head provides rough pixel locations for each spot by finding local maxima in the image above an intensity threshold of 0.995, selected from the TensorFlow model’s post-processing threshold. The peaks are found using the peak_local_max function from^28^. To refine these rough pixel locations, we add the X and Y offsets to the integer pixel locations, yielding sub-pixel locations.

#### Model training

We trained the model using 849 training images, 95 validation images, and 94 test images previously described^6^. We trained the model with stochastic gradient descent with Nesterov momentum, a learning rate of 0.01, and a momentum of 0.9. To increase diversity, we augmented the spot locations with rotation (*±*180*^◦^*), random flips, and zooms (0.8-1.2x). Only after transforming the points did we generate the ground truth matrices as described above. We trained the model for 10 epochs and scheduled the learning rate to decrease by a factor of 0.99*^epoch^*. The custom loss function is described in detail in^6^. Briefly, the total loss combines the classification loss (weighted categorical cross-entropy) and the regression loss, given by the smooth L1 loss (*σ* = 3) for pixels within a Chebyshev distance *d ≤* 1.5 of the spot. We combine the two losses by weighting the classification loss five-fold higher than the regression loss, then return the scalar value for backpropagation. We kept the best validation loss checkpoint from epoch 3, seed 1.

### Quantification and statistical analysis

#### Segmentation evaluation metrics for Mesmer and Caliban’s segmentation module

We generated a suite of segmentation metrics to quantify Mesmer’s performance, as reported in^3^. Briefly, we used a Hungarian LAP on the intersection-over-union (IoU) matrix. For a match to be considered 1:1, the IoU had to be greater than 0.6. We used unmatched objects with IoU *≥* 0.1 to build a graph that determined the segmentation failure mode: 1-to-2 (splits), 2-to-1 (merges), or many-to-many (catastrophes). After determining the matched failure modes, we classified any isolated cells as missed or gained. We used the TissueNet v1.1 test split, which originally contained 1,324 images, but excluded four spleen images whose nuclear labels did not match the nuclei. Excluding them did not change the PyTorch or TensorFlow model evaluation results.

We compared Caliban’s nuclear segmentation module with the generalist segmentation module Cellpose-SAM^17^. To ensure an even comparison, we tuned Cellpose-SAM’s cell probability threshold on the validation set before scoring using the same metrics as above.

#### Cell tracking evaluation metrics

To generate our graph comparing the predicted lineage reconstruction to the ground truth, we used an adapted version of the metric calculations described above. Cells are matched at an IoU *≥* 0.8. A division is correct only if the parent and daughters both match. A division off by one frame still counts as a correct division. A mismatched division counts as both a false positive and a false negative. The counted divisions are pooled over all 12 time lapses. Finally, because we use the ground-truth masks, sweeping IoU cutoffs from 0.5 to 0.9 does not change the results. We use two metrics to determine how well lineages were reconstructed: target effectiveness and association accuracy^32^. Target effectiveness measures the longest stretch of time a track is accurately tracked, normalized by its track length. It is calculated by the number of frames accurately tracked for one object divided by the total number of ground truth frames for that object. Association accuracy represents how well the model links tracks between frames. AA is calculated by dividing the number of correct linkages between targets by the total number of linkages in the ground truth.

We compared Caliban’s tracking module with Trackastra^22^ by running it on the same test set.

#### Spot detection evaluation metrics

Since spot coordinates are sub-pixel instead of integer values, we needed a way to match spots to an acceptable tolerance. To benchmark the spot detection model’s performance, we used a mutual nearest neighbors method for comparing ground truth and predicted spots. The predicted and true spot are matched only if they are each other’s nearest neighbor (*τ ≤* 1 px apart). A predicted spot that is outside of the threshold distance of a ground truth spot is considered a false positive. If there are two or more predicted spots within the threshold distance of a ground truth spot, the closest is considered a true positive, and the remaining spot(s) are considered false positives. Precision, recall and F1 are calculated per image and averaged together. All benchmark images are 128 *×* 128, so tiling was not evaluated.

### Training, inference, and benchmark hardware

#### Hardware

All models were trained on a custom compute server equipped with two AMD EPYC 9354 32-core sockets, 755GB of RAM and six NVIDIA RTX 6000 Ada GPUs, each with 48 GB of VRAM, although training each model was only done on one of these GPUs. To confirm that these models could be run on a diverse array of hardware, we ran inference on several platforms. We ran inference on the same compute server used for training, using either one GPU (RTX 6000 Ada) or the CPU limited to 4 threads (EPYC 9354). We also ran inference on a different compute server equipped with a GTX 1080 Ti GPU with 11GB of VRAM, an AMD Ryzen 9 5950X 16-core processor, and 128GB of RAM. Finally, we also ran inference locally on an Apple MacBook Pro, 16-inch, Nov 2023 model (M3 SoC), with 36GB of RAM, a 12-core CPU, and an 18-core integrated GPU.

#### Benchmarking

Model benchmarking was done on the six platforms listed above. Each benchmarking run was done using 4 CPU threads without TensorFloat-32 recasting to maintain precision. We excluded model loading and warm-up time from the time calculations. We ran the TensorFlow models only on the EPYC 9354 server, so we did not directly compare TensorFlow and PyTorch speed; the other platforms only re-scored those predictions. Data and weights were identical across machines and verified with a transferred checksum manifest. PyTorch outputs were validated to be identical across all six platforms for each of the four models. The TF and PyTorch models were scored with the same metrics code. For the PyTorch arm of the benchmarking, we used PyTorch 2.11.0+cu128 and Python 3.14.3. For the TF arm, we used TensorFlow 2.8.4, DeepCell 0.12.10, DeepCell-Toolbox 0.12.1, deepcell-spots 0.4.2, deepcell-tracking 0.6.5, and Python 3.10.12.

Mesmer, nuclear segmentation and tracking scores are pooled from counts over all images (or movies). Spot detection scores are means of per-image scores. 95% confidence intervals are percentile bootstrap intervals from 1,000 resamples of images (movies for tracking). Differences between models use a paired bootstrap, with the same resamples for both models.

## Additional resources

PyTorch Mesmer GitHub Repository: https://github.com/vanvalenlab/torch-mesmer

PyTorch Spots GitHub repository: https://github.com/vanvalenlab/torch-spots

PyTorch Caliban’s nuclear tracking model GitHub repository: https://github.com/vanvalenlab/torch-tracking

PyTorch Caliban’s nuclear segmentation model GitHub repository: https://github.com/vanvalenlab/torch-dynamicnuclearnet

TF vs. PyTorch benchmarking repository: https://github.com/vanvalenlab/torch-publication-benchmark

## Notes

https://github.com/vanvalenlab/torch-mesmer

https://github.com/vanvalenlab/torch-spots

https://github.com/vanvalenlab/torch-tracking

https://github.com/vanvalenlab/torch-dynamicnuclearnet

https://github.com/vanvalenlab/torch-publication-benchmark

